# Epigenetic attenuation and tuning of gene expression on the human inactive X chromosome

**DOI:** 10.64898/2026.12.17.774638

**Authors:** Neha V. Bokil, David C. Page

## Abstract

In human somatic cells, Chr X exists in two epigenetically distinct states: Xa (active) and Xi (inactive). While hundreds of Xa-expressed genes are silenced on Xi, 60 or more genes are expressed there, but at reduced levels compared with Xa. Seeking mechanistic explanations for these lower levels, we characterized Xa and Xi chromatin quantitatively, at high resolution, using our linear modeling/sex chromosome aneuploidy (LM/SCA) platform. We tracked the activating mark H3K4me3, the repressive mark H3K27me3, and the boundary element CTCF. On Xi, H3K4me3 and CTCF marked the promoters of Xi-expressed but not Xi-silent genes, and among Xi-expressed genes the level of promoter H3K4me3 correlated with the strength of Xi expression. Nonetheless, H3K4me3 and CTCF were consistently lower at Xi-expressed promoters compared to the same promoters on Xa. Conversely, H3K27me3 was systemically elevated on Xi compared to Xa, even at Xi-expressed genes. Unlike Xi, the chromatin profile of Xa closely resembled those of autosomes. Taken together, our findings reveal that activating and repressive chromatin modifications are engaged in attenuating Xi gene expression systemically and tuning its level gene by gene. We suggest that gene-by-gene tuning and attenuation of Xi expression constitute vital components of dosage compensation in humans.

## INTRODUCTION

In somatic cells of eutherian mammals, Chr X exists in two cytologically and epigenetically distinct states: Xa (the active X) and Xi (the inactive X)^1–3^. During peri-implantation development of XX embryos, one copy of Chr X is randomly inactivated in each cell. This results in coating in *cis* by the XIST lncRNA, removal of active chromatin marks such as H3K4me3^4^ (hereafter, K4me3), establishment of silencing marks such as H3K27me3^5– 7^ (hereafter, K27me3), late replication of Xi, and physical condensation of the chromosome^8^.

Despite this repressive configuration, 60 or more Xa-expressed genes are transcribed from human Xi, albeit at lower levels than on Xa^9^. Several hypotheses have been offered to explain how some genes are transcribed from Xi – but most are not – including differences in histone marks between Xi-expressed and Xi-silent genes^10– 13^, clustering of Xi-expressed genes into “escape domains”^14,15^, and boundary elements separating transcriptionally active and silent regions of the chromosome^12,16^. No molecular explanation has been found for the lower expression of human Xi-expressed genes as compared with their counterparts on Xa.

Most molecular and epigenetic studies of Xi are conducted in mouse models, but Xi biology is markedly different in humans and mice. Only 13 Chr X genes are expressed on Xi in mice^17^, compared to 60 or more in humans. Xi is not required for female viability in mice: mice with monosomy X survive to term and are fertile^18^. By contrast, 99% of human fetuses with monosomy X abort spontaneously. Although mouse models are crucial for understanding mechanisms of X chromosome inactivation (XCI), analyses of human Xi are needed to define the molecular foundations of gene expression there.

On human Xi, the roles of histone modifications in gene expression and silencing have been explored in transformed cancer cell lines. Immunofluorescence microscopy studies revealed that human Xi is broadly depleted for K4me3 and enriched for K27me3^7,11^. A ChIP-seq study of K4me3 and K27me3 levels found evidence of epigenetic differences between silent and expressed genes on Xi^13^. These analyses were limited by their reliance on pairwise comparisons of XX and XY cancer cell lines or by their dependence on fortuitously informative SNPs in XX cancer cell lines with skewed XCI. Because Xi expression levels (relative to Xa) vary gene by gene^9^, a systematic, comprehensive exploration of regulatory mechanisms should consider not only whether a gene is Xi-expressed or Xi-silent but also the level of Xi expression. Indeed, no study to date has systematically compared the epigenetic state of genes on Xi with their counterparts on Xa. A quantitative, high-resolution study of K4me3 and K27me3 levels across all human Chr X genes – both on Xa and on Xi – could shed light on the roles these histone marks play in gene regulation there.

A central question is how some Chr X genes are expressed on Xi in the midst of silenced chromatin. Previous work suggested a role for CCCTC-binding factor (CTCF), which demarcates boundaries between euchromatin and heterochromatin elsewhere in the genome. On mouse Xi, CTCF binding at promoters has been proposed to separate and insulate expressed and silent genes on a gene-by-gene basis^16^. On human Xi, researchers have speculated that CTCF demarcates larger domains of expression (“escape domains”) rather than individual Xi-expressed genes^16,19^. Published data on CTCF binding on human Xi is limited to three genes: *XIST*^20^, *EIF2S3X*^16^ and *UBA1*^9,12^. An Xi-wide examination of CTCF localization in humans could clarify the role of this factor in Xi gene expression.

Our lab previously developed a linear modeling/sex chromosome aneuploidy (hereafter, LM/SCA) platform to quantify and compare the transcriptional landscapes of human Xi and Xa^9,21,22^. Here we extend the LM/SCA platform beyond transcriptomics to reconstruct the chromatin landscapes of human Xa and Xi systematically and quantitatively. Specifically, we profiled K4me3, K27me3, and CTCF in lymphoblastoid cell lines derived from individuals with one to four X chromosomes using CUT&RUN and employed linear modeling to quantify these features along both Xa and Xi. The “n-1 rule” states that, in diploid human somatic cells, every copy of Chr X beyond the first is in the Xi conformation^23^. Our analyses spanned cell lines with zero, one, two, or three copies of Xi, allowing us to quantify epigenetic features on both Xa and Xi with higher confidence and precision than pairwise comparisons of XX and XY cells would offer.

This modeling of the chromatin landscapes of Xa and Xi allowed us to address each of the questions summarized in Fig. 1A, including the following: What chromatin features distinguish human Xi from Xa? How are most Xa-expressed genes silenced on human Xi while others are expressed there? Does the chromatin of Xi-expressed genes differ on Xa and Xi in a manner that explains their lower expression on Xi?

## RESULTS

### Employing the LM/SCA platform to reconstruct the chromatin landscapes of Xa and Xi

We used CUT&RUN to characterize the genomic distributions of K4me3, K27me3, and CTCF in lymphoblastoid cell lines (LCLs) derived from 25 unrelated individuals representing 11 different sex chromosome constitutions that collectively span one to four X chromosomes^9^ (Table S1, Fig. 1B). For each of the three marks, we empirically defined a reference set of peaks across Chr X (Methods). Employing these reference sets, we quantified K4me3 at Chr X peaks and promoters in LCLs from 23 unrelated individuals, K27me3 at Chr X peaks and gene bodies in 23 individuals, and CTCF levels at Chr X peaks and promoters in nine individuals (Fig. 1C). For purposes of analysis, we defined a promoter as the 2-kb region centered on an annotated transcription start site.

**Figure 1.**
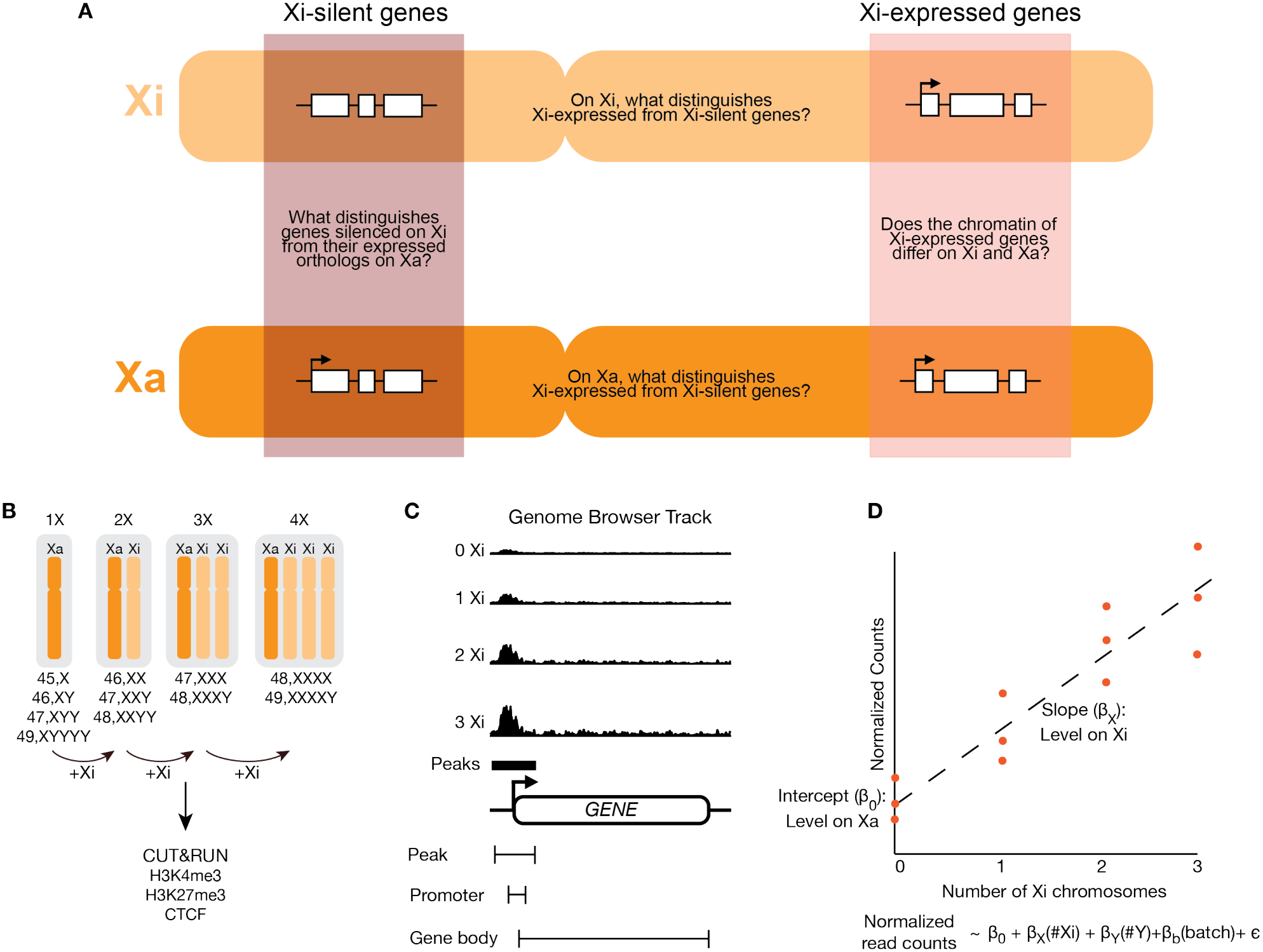
Characterizing chromatin marks on Xa and Xi. A: Linear modeling allows for four different pairwise comparisons: Between Xi and Xa (top and bottom) as well as between Xi-silent and Xi-expressed genes (left and right). B: Naturally occurring variation in Xi copy number in the human population. CUT&RUN for K4me3, K27me3, and CTCF was performed in cell lines from individuals with one to five sex chromosomes. C: Schematic representing density of a given chromatin mark in a genomic region (genome browser tracks). D: Linear modeling strategy to estimate levels of each chromatin feature on Xa and Xi.

Across all regions of interest, we used linear regression to model levels (*i*.*e*., normalized counts) of a given mark as a function of Chr X copy number, controlling for Chr Y copy number and sequencing batch (Fig. 1D). This allowed us to determine the change in the level of each chromatin mark per copy of Chr X. Because each copy beyond the first is an Xi, the slope of the linear regression indicates the level of that mark on Xi. The intercept, representing karyotypes with one Xa and no Xi, indicates the level on Xa (Fig. 1D). Thus, LM/SCA analysis allowed us to characterize the chromatin landscape of Xa and Xi quantitatively and systematically.

We previously classified Chr X genes (protein-coding and well-characterized lncRNA) as silent or expressed on Xi^9^. Applying this prior classification, we divided 824 Chr X genes into four groups (Table S2): genes expressed from Xa but not Xi in LCLs (hereafter, Xi-silent; n = 274); genes expressed from both Xa and Xi in LCLs (Xi-expressed; n = 65); genes expressed from neither Xa nor Xi in LCLs (LCL-silent; n = 484); and genes expressed from Xi but not Xa (*XIST*, the only gene in this category). We compared our chromatin findings across these four groups of genes.

### On Xi, K4me3 marks the promoters of Xi-expressed but not Xi-silent genes

We assessed the quality of our K4me3 data by confirming that Chr X peaks were disproportionately located at the promoters of genes expressed in LCLs. On Chr X, we identified a total of 1,054 K4me3 peaks, 394 of which overlapped the promoters of 397 genes (Fig. S1A). Of these 394 promoter K4me3 peaks on Chr X, 331 (84%) are associated with LCL-expressed genes. As mentioned earlier, we operationally defined a promoter as the 2-kb region centered on an annotated transcription start site. Defined this way, somatically active promoters comprise 1.2% of Chr X, with the promoters of LCL-expressed genes comprising 0.5% of Chr X. Parsing these numbers, we see that 31% of K4me3 peaks in LCLs (331 of 1,054 peaks) are located in the 0.5% of Chr X comprising the promoters of LCL-expressed genes. This 60-fold enrichment confirms the quality of the K4me3 data and mapping.

Viewed from another perspective, of 356 LCL-expressed Chr X genes, 328 (92%) displayed a K4me3 peak at their promoter. Conversely, of 484 LCL-silent Chr X genes, only 69 (14%) showed a K4me3 promoter peak in one or more of the sex chromosome constitutions studied (Fig. S1B), and K4me3 levels at these 69 promoters were significantly lower than those of expressed genes (Fig. S1C).

We assigned each of the 394 promoter K4me3 peaks to Xa, Xi, or both through linear modeling in our Chr X dosage series (Fig. 1D). To illustrate this, we will discuss peaks at the promoters of four representative genes: *PRPS2*, an Xi-silent gene; *KDM6A*, an Xi-expressed gene; *NAP1L3*, an LCL-silent gene; and *XIST*. Examining peak profiles revealed that the Xi-silent gene *PRPS2* had K4me3 at its Xa promoter but no increase in K4me3 signal with increasing Xi copy number (Fig. 2A), indicating that its Xi promoter lacks K4me3. This was confirmed by linear modeling (Fig. 2B), which yielded an intercept (Xa level) of 94 and a slope (Xi level) of - 0.7 (FDR: 0.89). By contrast, the promoter of the Xi-expressed gene *KDM6A* was marked by K4me3 on both Xa (intercept=173) and Xi (slope=157, FDR=3.9^-06^) (Fig. 2C-D), consistent with *KDM6A* expression from Xa and each copy of Xi. The promoter of *NAP1L3*, an LCL-silent gene, showed little or no K4me3 signal on either Xa or Xi (Fig. S1D-E). Finally, the *XIST* promoter was marked by K4me3 only on Xi (Fig. 2E), with an Xa level of 29 and an Xi level of 154 (FDR=4.4^-09^) (Fig. 2F), consistent with Xi-specific expression.

**Figure 2.**
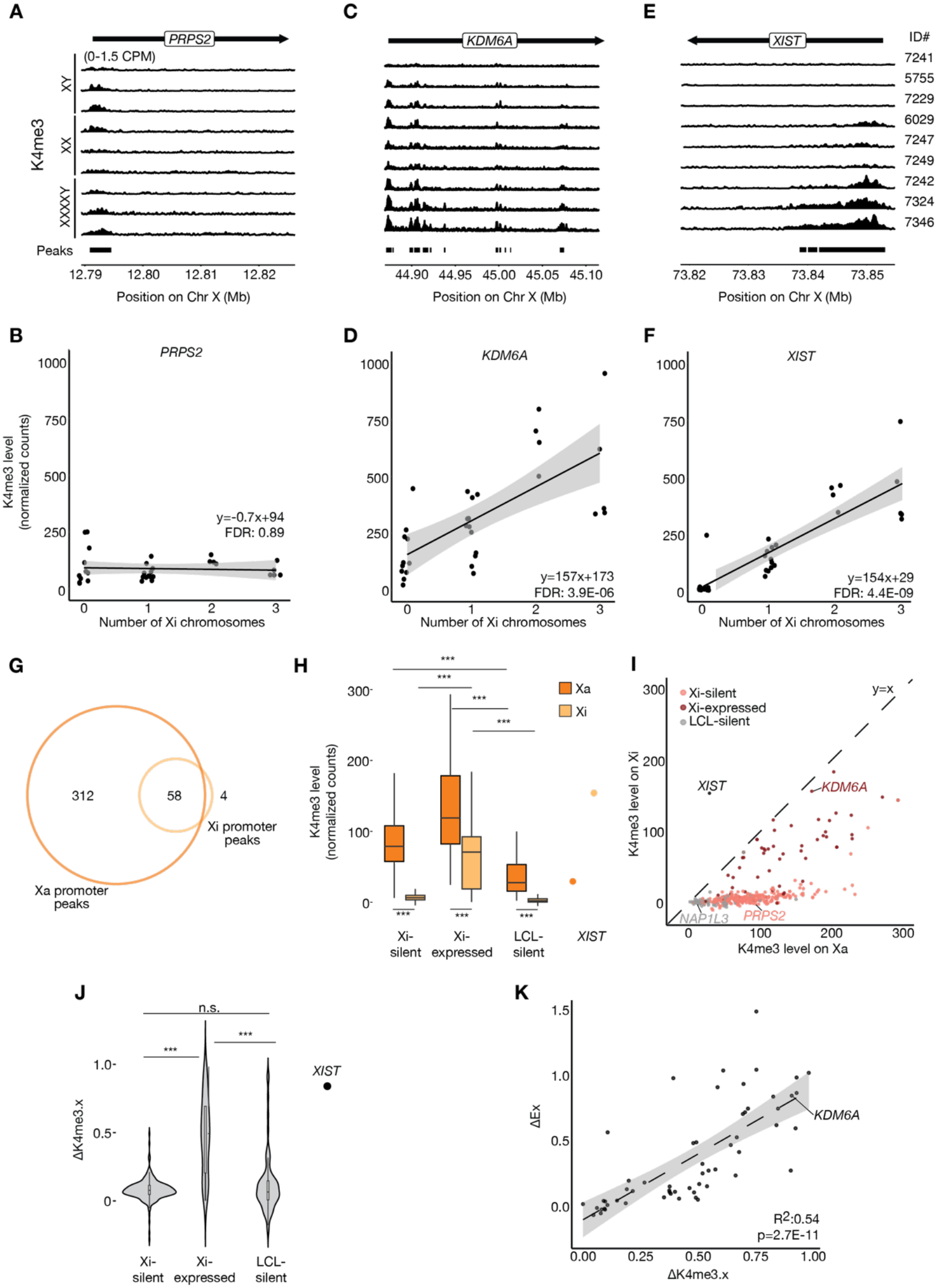
K4me3 marking of active promoters on Xa and Xi. A-F: CUT&RUN genome browser tracks and scatterplots of K4me3 levels at promoters of Xi-silent gene *PRPS2* (A-B), Xi-expressed gene *KDM6A* (C-D), and *XIST* (E-F). For browser tracks, Y-axis scale is 0-1.5 counts per million (CPM). “Peaks” depict regions in the consensus peak set. For scatterplots, FDR values < 0.05 indicate slopes significantly different from 0. G: Venn diagram of K4me3 promoter peaks on Xa and Xi. H: Comparison of K4me3 levels on Xa and Xi at promoter peaks in four gene categories. I: Scatterplot showing gene-by-gene comparison of K4me3 levels at promoters on Xa and Xi. J: Violin plots of ΔK4me3.x values across different XCI categories. K: Scatterplot showing gene-by-gene comparison of ΔK4me3.x and ΔEx values.

Of the 394 promoter K4me3 peaks, 312 were specific to Xa, four were specific to Xi, 58 were present on both Xa and Xi, and 20 could not be assigned definitively (Fig. 2G). Of all expressed genes, *XIST* was the only gene with Xi-specific promoter peaks. Among the 355 LCL-expressed protein-coding genes, 324 (91%) had one or more promoter K4me3 peaks on Xa. Conversely, among 484 LCL-silent protein-coding genes, only 56 (11%) had a K4me3 promoter peak on Xa. Among 65 Xi-expressed genes, 45 (69%) had a K4me3 peak on Xi. Conversely, among 758 genes that were either LCL-silent or Xi-silent, only 19 (2.5%) had a K4me3 promoter peak on Xi. Thus, the presence or absence of K4me3 at a gene’s Xi promoter predicts the expression or silencing of that gene on Xi – in parallel with what we observe on Xa.

The X-linked gene *UBA1* illustrates the molecular precision with which K4me3 marking distinguishes active and silent promoters on Xi. We and other investigators have reported that *UBA1* has two distinct transcription start sites, separated by 3 kb, with one promoter active on both Xa and Xi, and the other active only on Xa^9,12^. As shown in Fig. S2, our reference set of K4me3 peaks includes one that spans both transcription start sites. We quantified K4me3 on Xa and Xi at the two promoters. We found that, while both *UBA1* promoters show K4me3 on Xa, only the Xi-active promoter shows K4me3 on Xi (Fig. S2A-D). K4me3 marks active promoters on Xi with specificity and precision.

### K4me3 is consistently elevated at Xa promoters compared to their Xi counterparts

Having scored the presence or absence of K4me3 at Xa and Xi promoters, LM/SCA analysis allowed us to quantitatively compare K4me3 levels at the same gene on Xa and Xi (Table S3). At Xi-silent gene promoters, median K4me3 levels on Xa were 10-fold those on Xi – a finding consistent with expectations. More surprising was the finding that, at Xi-expressed gene promoters, median K4me3 levels on Xa were 1.8-fold (80% higher than) those on Xi (Fig. 2H). Indeed, when examined on a gene-by-gene basis, the promoters of protein-coding genes consistently showed higher K4me3 levels on Xa than Xi (Fig. 2I). *XIST* was the only gene on Xi whose promoter was marked by K4me3 more strongly on Xi than Xa. These quantitative results of linear modeling provided the first evidence at the chromatin level that Xi-expressed genes – commonly said to “escape X inactivation” – are chromatin-attenuated on Xi compared to Xa.

### K4me3 levels at Xi promoters predict not only the presence but also the level of Xi expression

To probe more deeply, we created a metric to facilitate comparisons of our Xa/Xi K4me3 findings with other omic measures. This new gene-by-gene metric, which we will refer to as ΔK4me3.x, is calculated by dividing the slope of the linear regression (representing a gene’s promoter on Xi) by the intercept (representing the same promoter on Xa; Fig. 1D). For genes with multiple K4me3-marked promoters, we divided the sum of all slopes by the sum of all intercepts. In effect, ΔK4me3.x represents, for any given gene, the fraction of the level at the Xa promoter that is seen at the same promoter on Xi. ΔK4me3.x values near zero indicate that the Xi promoter has little or no K4me3 compared to its Xa counterpart. ΔK4me3.x values near one indicate equal levels of K4me3 on the Xa and Xi promoters. Values between zero and one indicate reduced but nonzero levels at the Xi promoter relative to Xa.

Surveying all Xi-silent genes, we found that they displayed a median ΔK4me3.x of 0.09, while Xi-expressed genes had a median ΔK4me3.x of 0.5, confirming that Xi-silent genes have little or no K4me3 at their Xi promoters while Xi-expressed genes exhibit promoter K4me3 levels approximately half those of Xa (Fig. 2J).

We then asked whether, among Xi-expressed genes, higher ΔK4me3.x values are predictive of stronger Xi expression by comparing these values with our analogous expression metric, ΔEx^9^. Indeed, the two metrics were positively correlated (R-squared = 0.54), indicating that, among Xi-expressed genes, the level of promoter K4me3 marking (relative to Xa) tracks with the strength of Xi expression (again, relative to Xa) (Fig. 2K).

### The repressive mark K27me3 is systemically elevated on Xi compared to Xa

During XCI, *XIST* RNA recruits Polycomb repressive complex 2 (PRC2), an H3K27 methyltransferase, to Xi^7^. To determine if PRC2’s product, K27me3, is globally and uniformly enriched on human Xi, we divided Chr X into 154,908 windows, each 1 kb in length, and used linear modeling to estimate the level of this repressive mark in each window (Fig. 3A). K27me3 levels were elevated on Xi compared to Xa in 79% of windows (Fig. 3A-B), consistent with prior observations using immunofluorescence microscopy^7^. K4me3 and IgG controls displayed more modest global differences between Xa and Xi (Fig. S3A-D).

**Figure 3.**
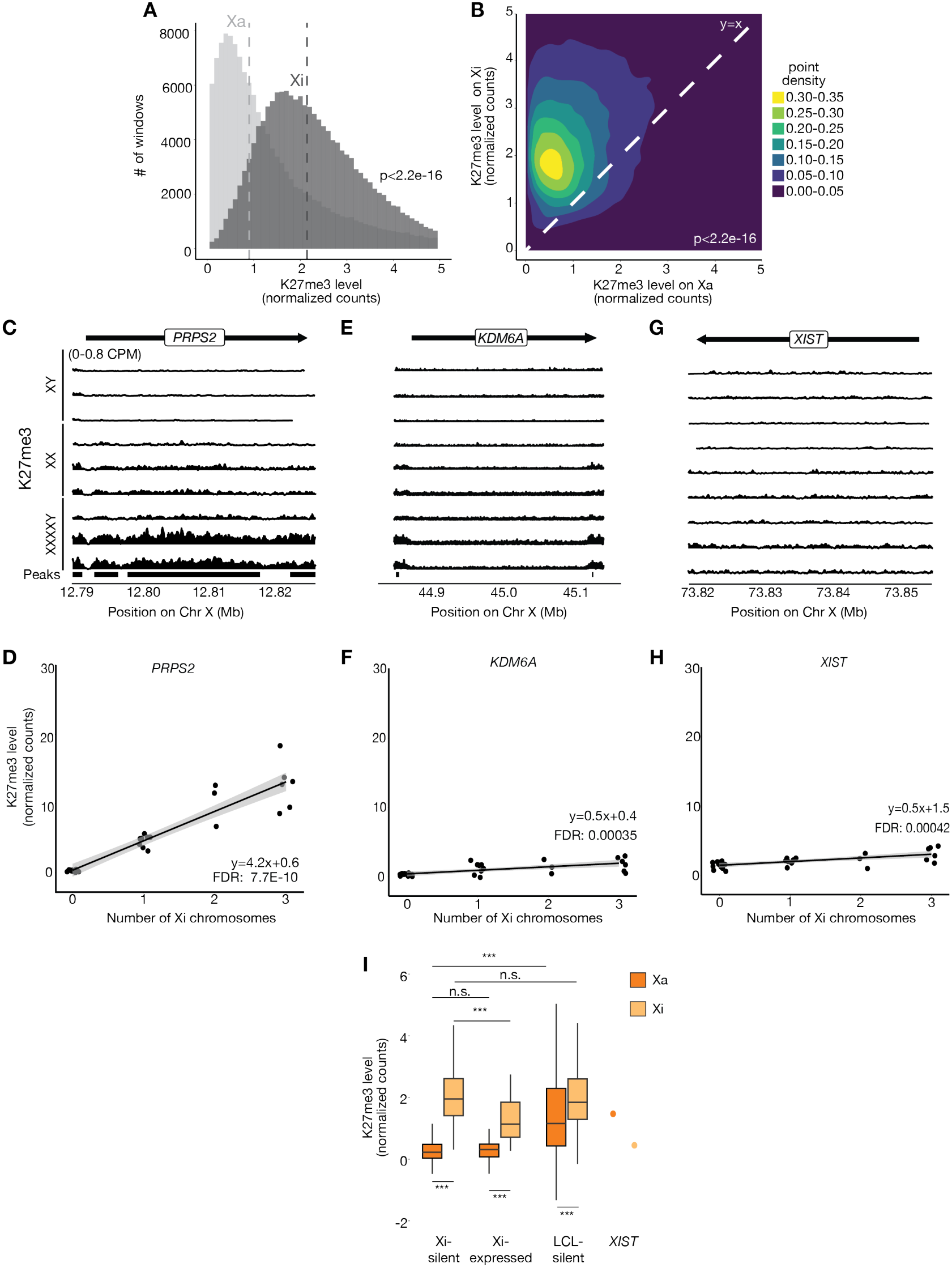
K27me3 marking of transcriptionally repressed genes on Xa and Xi. A: Distribution of K27me3 levels across 154,908 1-kb windows in Xa and Xi. Dashed vertical lines indicate medians of Xa and Xi distributions. Mann-Whitney U test was used to compare distributions. B: Kernel density estimation diagram comparing K27me3 levels (in points per unit area) on Xa and Xi in each of the 154,908 windows. Wilcoxon signed-rank test was used to compare Xa and Xi levels across 1-kb windows. C-H: CUT&RUN genome browser tracks and scatterplots of K27me3 levels at peaks corresponding to select Chr X genes across different expression categories: *PRPS2* (Xi-silent) (C-D), *KDM6A* (Xi-expressed) (E-F), and *XIST* (G-H). For browser tracks, Y-axis scale is 0-0.8 counts per million (CPM). “Peaks” depict regions in the consensus peak set. For scatter plots, FDR values < 0.05 indicate slopes significantly different from 0. I: Comparison of gene body K27me3 levels on Xa vs Xi across four gene categories.

### Xi-expressed genes display more K27me3 on Xi than on Xa

On Chr X, we identified 6,311 K27me3 peaks. These peaks were broader and less sharply defined than the 1,054 K4me3 peaks discussed earlier. Accordingly, we quantified K27me3 levels across entire gene bodies as well as across peaks. We utilized linear modeling to estimate, on Xa and Xi, K27me3 levels in gene bodies, normalizing for gene length (Table S4).

We examined these K27me3 values on a gene-by-gene basis. To illustrate our findings, we return to our four representative genes: *PRPS2*, an Xi-silent gene; *KDM6A*, an Xi-expressed gene; *NAP1L3*, an LCL-silent gene; and *XIST*. Inspection of genome tracks at the Xi-silent gene *PRPS2* (Fig. 3C) revealed that its body had little or no K27me3 marking on Xa (intercept=0.6) but considerable marking on Xi (slope=4.2, FDR=7.7e-10) (Fig. 3D). By contrast, the Xi-expressed gene *KDM6A* displayed little or no K27me3 on either Xa (intercept=0.4) or Xi (slope=0.5, FDR=3.5e^-4^) (Fig. 3E-F). Notably, this Xi-expressed gene was immediately flanked by regions of high K27me3 on Xi but not Xa (Fig. 3E). *NAP1L3*, an LCL-silent gene, was marked by K27me3 on both Xa and Xi (intercept=3.6, slope=6.6, FDR=6.9e^-6^) (Fig. S4A-B). Finally, *XIST* showed little or no K27me3 on Xi and a modest level of K27me3 on Xa, where it is not expressed (intercept=1.5, slope=0.5, FDR=4.2e^-4^) (Fig. 3G-H). (The significant positive slopes for both *KDM6A* and *XIST* likely reflect increased genomic background with higher Xi copy number rather than true K27me3 signals as neither gene was associated with a peak in our reference set of peaks, and their K27me3 signals were consistently lower than IgG negative controls (Fig. S4C-D). By contrast, both *PRPS2* and *NAP1L3* had peaks in our reference set, and their K27me3 signals exceeded those of IgG controls with increasing Xi copy number (Fig. S4E-F).)

We then compared our K27me3 findings on Xa and Xi across all 824 Chr X genes examined, comprising 340 LCL-expressed genes whose Xi-expression status was known (274 Xi-silent and 66 Xi-expressed) and 484 LCL-silent genes (Fig. 3I). On Xa, the 340 LCL-expressed genes had consistently low K27me3 levels on Xa regardless of whether the genes were Xi-silent or Xi-expressed. On Xi, the 340 LCL-expressed protein-coding genes displayed much higher K27me3 levels; this was true not only for Xi-silent genes but also, surprisingly, for Xi-expressed genes (Fig. 3I). These results reinforced our finding with K4me3 that Xi-expressed genes – commonly said to “escape” X chromosome inactivation – are chromatin-attenuated on Xi compared to Xa (Fig. 2H). In keeping with these trends, LCL-silent genes displayed high levels of K27me3 on Xa and even higher levels on Xi (Fig. 3I). Remarkably, the Xi level of this repressive mark at Xi-expressed genes most closely resembled the Xa level at LCL-silent genes (Fig. 3I). Despite all of this, K27me3 levels help explain why some genes are Xi-expressed while others are Xi-silent: K27me3 levels on Xi were about twice as high at Xi-silent genes as at Xi-expressed genes (Fig. 3I).

### CTCF separates active promoters from heterochromatin on human Xi

We observed that, at *KDM6A* and many other Xi-expressed genes, levels of the repressive mark K27me3 were high on Xi immediately upstream of the gene but declined abruptly at the transcription start site, where levels of the activating mark K4me3 were elevated (Fig. 2C, Fig. 3C). This raised the prospect of spatially precise modulation of chromatin structure at the promoters of these Xi-expressed genes. Disteche and colleagues had previously demonstrated that CTCF binding separated active from silent chromatin at two Xi-expressed genes (*Kdm5c* and *Eif2s3x*) in mice and at one Xi-expressed gene (*EIF2S3*) in humans^16^. Inspired by these findings, we hypothesized that CTCF binding might explain the abrupt transitions in K27me3 and K4me3 levels that we observed at the promoters of many Xi-expressed genes.

To test this hypothesis, we quantified CTCF binding across Xi and Xa using LM/SCA analysis, essentially as we had done with K4me3 and K27me3. We found that the promoters of Xi-silent genes such as *PRPS2, SPIN3*, and *HPRT1* displayed little or no CTCF binding on Xi; that is, these promoters showed no change in CTCF binding as Xi copy number increased (Fig. 4A-B, Fig. S5A-B, Table S5). By contrast, the promoters of Xi-expressed genes such as *KDM6A, KDM5C*, and *DDX3X* displayed strong CTCF binding on Xi; at these promoters, CTCF binding increased as Xi copy number increased (Fig. 4C-D, Fig. S5C-D). Remarkably, at these Xi-expressed promoters, binding of CTCF coincided precisely with the point where K27me3 levels declined and K4me3 became enriched (Fig. 2C, 3E, 4C).

**Figure 4.**
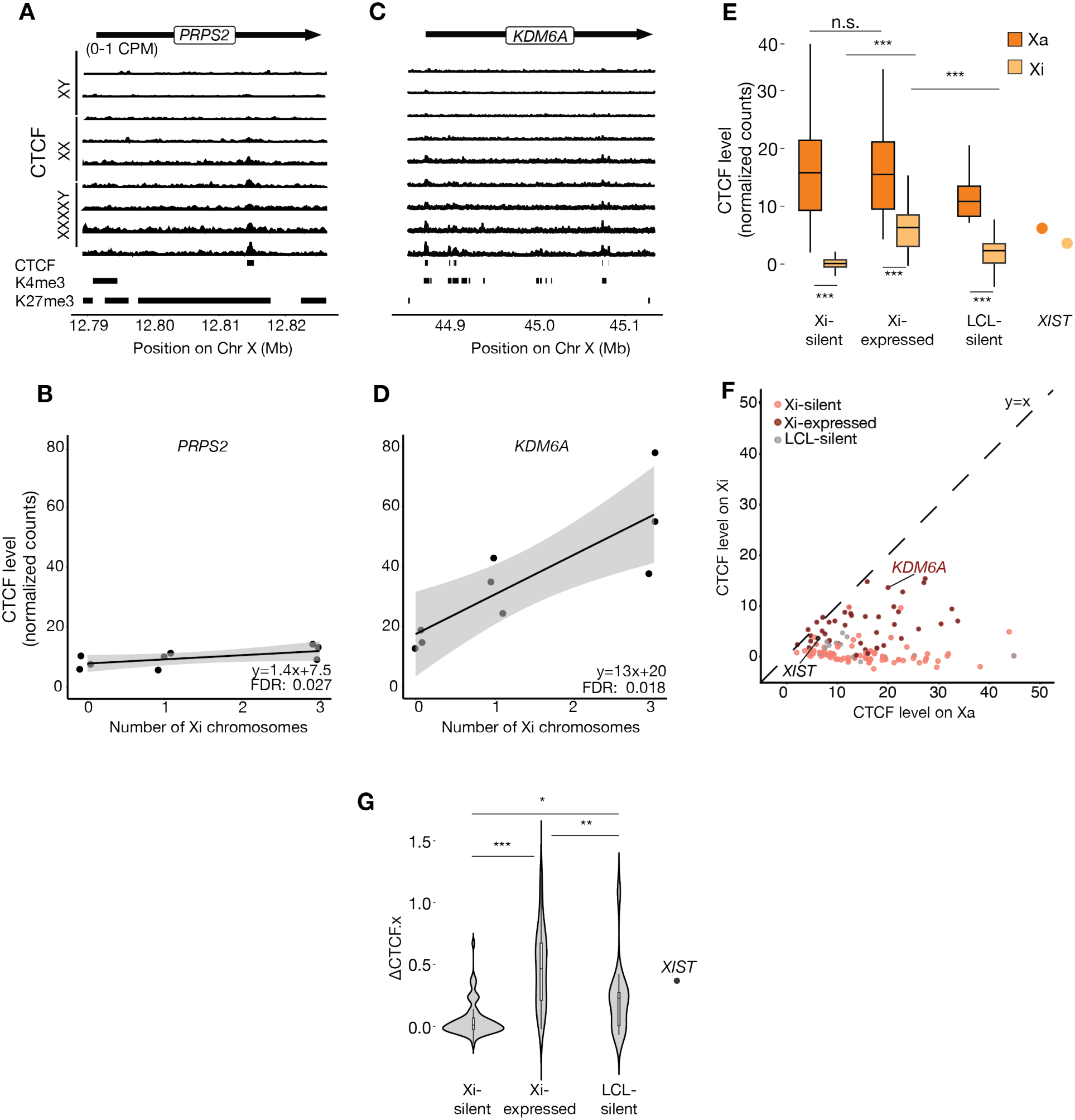
CTCF binds Xi promoters of Xi-expressed genes. A-D: CUT&RUN genome browser tracks and scatterplots of CTCF levels at peaks in promoters of Xi-silent gene *PRPS2* (A-B) and Xi-expressed gene *KDM6A* (C-D). For browser tracks, Y-axis scale is 0-1 counts per million (CPM). Peaks (shown below) depict regions in the consensus peak sets for CTCF, K4me3, and K27me3. For scatterplots, FDR values < 0.05 indicate slopes significantly different from 0. E: Comparison of CTCF levels on Xa vs Xi at promoter peaks across four gene categories. F: Scatterplot showing gene-by-gene comparison of CTCF levels at promoters on Xa and Xi. G: Violin plots of Δ CTCF.x at promoters across four gene categories.

Looking beyond these illustrative examples to all LCL-expressed genes, we observed a striking and highly significant difference on Xi between CTCF binding to Xi-silent and Xi-expressed promoters (Fig. 4E). As in our studies of K4me3 and K27me3, LM/SCA analysis also allowed us to compare CTCF levels at the same promoters on Xa and Xi (Fig. 4E, Table S5). At the promoters of Xi-expressed genes, median CTCF levels on Xa were 2.5-fold those on Xi (Fig. 4E). Examined gene by gene, Chr X promoters consistently displayed similar or higher CTCF levels on Xa as compared with Xi (Fig. 4F). These results reinforced our earlier findings with K4me3 and K27me3 that Xi-expressed genes are chromatin-attenuated on Xi compared to Xa.

Finally, to enable quantitative comparison of all LCL-expressed promoters on Chr X, we calculated Δ CTCF.x by dividing each promoter’s slope of regression (the CTCF level on Xi) by its intercept (the CTCF level on Xa). Xi-silent promoters had a median Δ CTCF.x value of 0.05, indicating that they display almost no CTCF binding on Xi compared to Xa. By contrast, Xi-expressed genes had a median Δ CTCF.x value of 0.4, confirming that on Xi these genes display about 40% of the CTCF binding observed on Xa (Fig. 4G).

Because both CTCF and K4me3 appeared at the promoters of Xi-expressed genes, we asked whether, gene by gene, the level of CTCF binding correlated with the level of K4me3. Indeed, X-linked promoters with consensus peaks for both CTCF and K4me3 exhibited a strong positive correlation between the two features on Xi (Fig. 5A). We observed no such correlation on Xa (Fig. 5B). Plotting Δ CTCF.x vs Δ K4me3.x corroborated the strong correlation between these two epigenetic hallmarks of Xi-expressed genes (Fig. 5C). We conclude that, in the midst of Xi’s generally repressive epigenetic environment, CTCF plays an outsized role, gene by gene, in enabling expression and even in tuning the levels of a critical activating mark.

**Figure 5.**
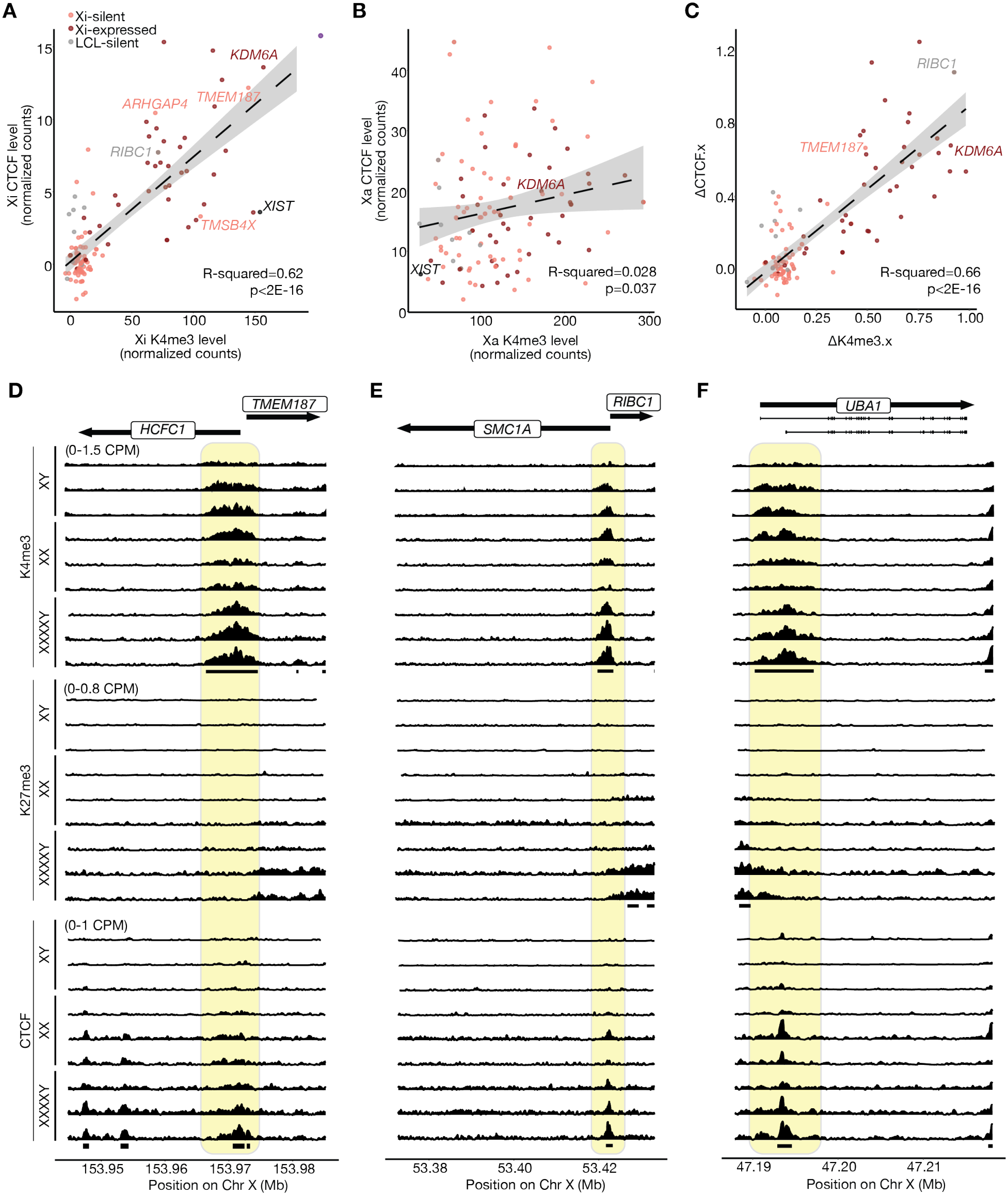
CTCF shields Xi promoters of Xi-expressed genes from upstream K27me3. A-B: Scatterplots showing gene-by-gene comparisons of K4me3 and CTCF levels on Xa (A) and Xi (B). C: Scatterplot showing gene-by-gene comparison of ΔK4me3.x and ΔCTCF.x values. D-F: CUT&RUN genome browser tracks of K4me3, K27me3, and CTCF at *HCFC1* (Xi-expressed) and *TMEM187* (Xi-silent); at *SMC1A* (Xi-expressed) and *RIBC1* (LCL-silent); and at *UBA1* (longer, Xi-silent transcript at top and shorter, Xi-expressed transcript below]). Y-axis scales for K4me3, K27me3, and CTCF are 0-1.5, 0-0.8, and 0-1 counts per million (CPM). respectively. Peaks are highlighted in yellow.

Three Xi-silent genes seemed to be exceptions to these observations but ended up proving their generality. The Xi-silent gene *TMEM187* showed a ΔCTCF.x value of 0.6 (Fig. 5C). This seemingly contradictory observation is explained by the fact that *TMEM187* shares its promoter with the Xi-expressed gene *HCFC1* (Fig. 5D). Similarly, *RIBC1* – an LCL-silent gene – showed a ΔCTCF.x value of 1.0 (Fig. 5C). This finding is explained by the fact that *RIBC1* shares its promoter with the Xi-expressed gene *SMC1A* (Fig. 5E). In both of these cases, CTCF binds between the two neighboring genes, forming a boundary between an Xi-silent (or LCL-silent) gene marked by K27me3 and an Xi-expressed gene with promoter K4me3 (Fig. 5D-E). Finally, the Xi-silent and Xi-expressed transcription start sites of *UBA1* are separated by a CTCF binding site (Fig. 5F). Taken together, these three cases illustrate the precision with which CTCF separates silenced and active genes or transcription start sites.

### The chromatin profile of Xa resembles those of autosomes while Xi stands apart

Having observed striking differences between Xi and Xa, we reasoned that it could be revealing to place our findings in the context of the entire genome, chromosome by chromosome. This could address whether the chromatin profile of Chr X is inherently different from those of autosomes. Fortunately, the K4me3, K27me3, and CTCF datasets that we generated for LM/SCA studies of Xi and Xa encompassed not only the sex chromosomes but also the autosomes. Accordingly, we analyzed each of the 22 autosomes together with Xi and Xa, including all protein-coding genes expressed in LCLs and focusing on K4me3 and CTCF levels at promoters and K27me3 levels in gene bodies.

The results were striking and unambiguous (Fig. 6). K4me3, CTCF, and K27me3 levels at LCL-expressed genes on Xa were visually and statistically indistinguishable from those on autosomes. By contrast, Xi-expressed genes showed lower K4me3, lower CTCF, and higher K27me3 levels on Xi than expressed genes showed on any autosome. Judged by these three measures, the chromatin profile of LCL-expressed genes on Xa is like that of any autosome, and Xi stands apart. Xi-expressed genes are epigenetically attenuated on Xi compared to either i) the same genes on Xa (Fig. 2H,I; Fig. 3I, Fig. 4E) or ii) other LCL-expressed genes on any of the 22 autosomes (Fig. 6).

**Figure 6.**
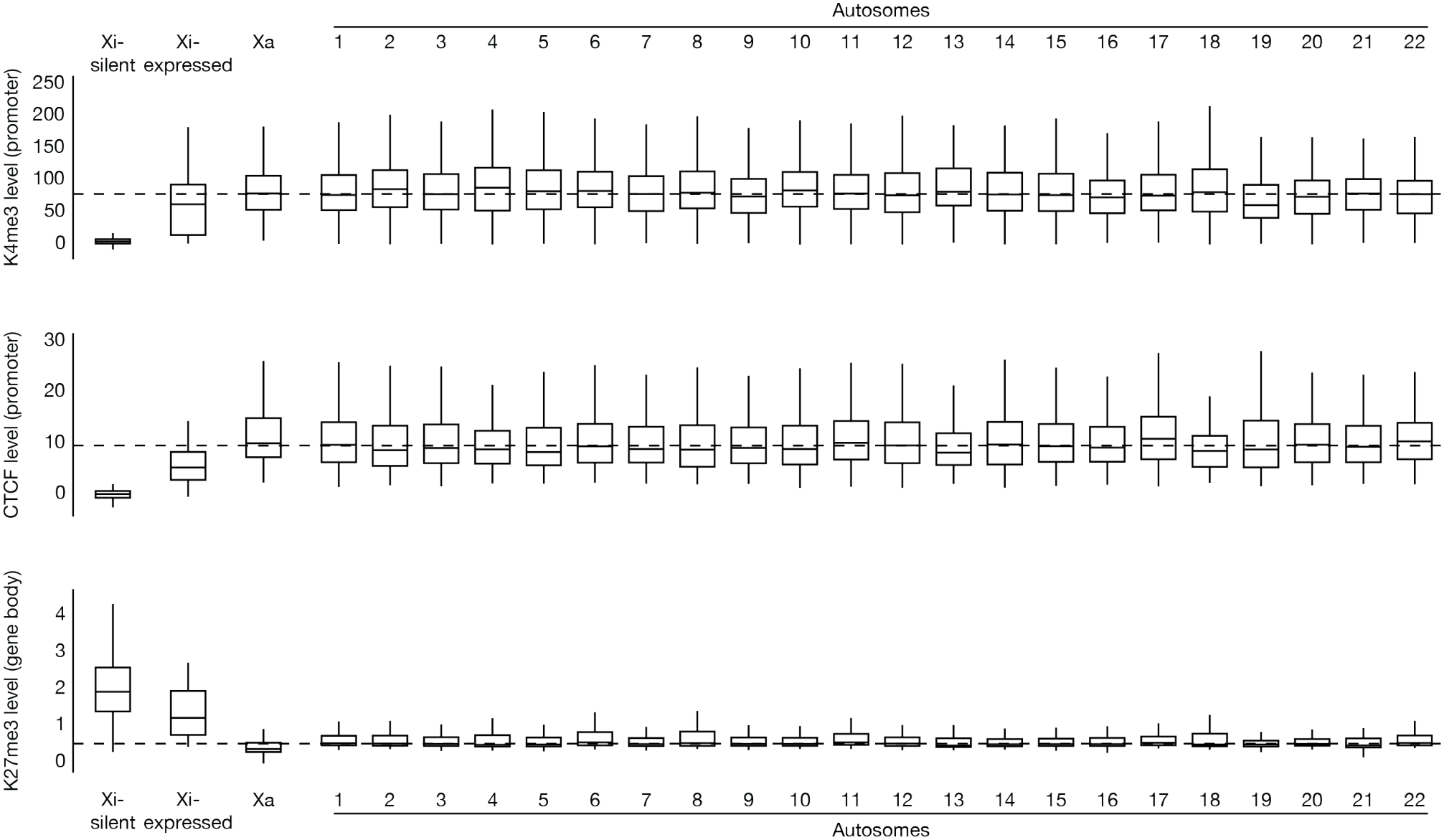
Comparison of levels (normalized counts) of K4me3, CTCF, and K27me3 at genes on Xi, Xa, and autosomes. In this figure, “Xi-silent” and “Xi-expressed” denote levels on Xi for these categories of Chr X genes. “Xa” denotes levels on Xa for all LCL-expressed Chr X genes. Results shown for individual autosomes, 1 through 22. All Chr X and autosomal analyses restricted to genes expressed in LCLs. In all three panels, dotted horizontal line denotes autosomal median.

## DISCUSSION

In human somatic cells, Chr X exists in two distinct epigenetic states: Xa and Xi. No DNA sequence differences consistently distinguish Xa and Xi. Indeed, the same copy of Chr X can be found in both the Xa and Xi configurations in the tissues of a 46,XX individual. While hundreds of Xa-expressed genes are transcriptionally silent on Xi, 60 or more genes are expressed there, but at reduced levels compared with Xa^9^. The degree of reduction in Xi gene transcription (compared to sequence-identical Xa counterparts) varies from gene to gene, but for each Xi-expressed gene the degree of reduction is remarkably conserved among cell types^9,22^. These prior results raised the possibility that transcription of Xi-expressed genes is epigenetically tuned on a gene-by-gene basis. However, this conjecture was based on transcriptomic data alone, offering no insight into the epigenetic mechanism(s) by which tuning of Xi gene expression might be achieved.

To address these questions, we systematically and quantitatively assayed three chromatin features – the activating mark K4me3, the repressive mark K27me3, and the boundary element CTCF – across Chr X in both its Xa and Xi configurations. Together, these analyses revealed two overarching aspects of Chr X epigenetics. First, nearly all X-linked genes – including those expressed on Xi – are epigenetically constrained on Xi as compared with Xa. There is no escaping the restrictive chromatin environment of Xi. Second, the expression levels of Xi-expressed genes are individually tuned through the interplay of multiple chromatin modifications, both activating and repressing.

We arrived at these two overarching insights by synthesizing several observations. We found that on Xi, the activating mark K4me3 is enriched at the promoters of Xi-expressed but not Xi-silent genes. Moreover, among Xi-expressed genes, the level of promoter K4me3 correlates with the strength of Xi expression. Nonetheless, the K4me3 level is consistently lower at Xi-expressed promoters compared to their epiallelic counterparts on Xa. In sum, K4me3 systematically distinguishes Xa from Xi epialleles while simultaneously differentiating among genes on Xi.

We also found that strongly Xi-expressed genes are depleted for the repressive mark K27me3. Such promoters are protected by CTCF, which sharply demarcates Xi-active from Xi-silent promoters, even within the same gene (*UBA1*, see Fig. 5F) or immediately adjacent genes (*SMC1A/RIBC1* and *HCFC1/TMEM187*, see Fig. 5D-E). Nonetheless, the repressive mark K27me3 is systemically elevated on Xi compared to Xa, even at Xi-expressed genes. Thus, our results with both K4me3 and K27me3 demonstrate that Xi-expressed genes, which are commonly said to “escape” X chromosome inactivation, are in fact chromatin-attenuated on Xi compared to Xa. This provides a mechanistic explanation for prior observations^9,14,22^ that Xi-expressed genes are consistently transcribed at lower levels on Xi than on Xa.

First identified in the 1980s^24^, Xi gene expression has been conceptualized in binary terms: a minority of Chr X genes were thought to “escape XCI” (based on evidence of expression from Xi) while most were “subject to XCI” (silenced). This binary, toggle-switch understanding of Xi gene expression has motivated systematic searches for Chr X genes that “escape”^14,25–28^ and for *cis*-acting DNA sequence elements that enable them to do so^29–31^. Our current findings support an alternative model whereby the level of attenuation (and expression) on Xi is tuned, gene by gene, via multiple epigenetic rheostats, including those examined in this study.

This model of Xi expression, tuned gene by gene, challenges our understanding of dosage compensation and how it is achieved in humans. Our recent studies have shown that Xa is expressed similarly in anatomic males and females^9,22^. Tuned Xi expression then means that some X-linked genes are expressed at modestly higher levels in females than in males. This runs counter to the classical view of dosage compensation as a mechanism of equalizing X-linked gene expression in males and females. We suggest that, in humans, dosage compensation does not invariably mean equalization of X-linked expression. We posit a more expansive, more inclusive understanding of dosage compensation in humans – one that takes account of tuned Xi gene expression in 46,XX females as counterbalanced by tuned Chr Y gene expression in 46,XY males.

Such a model of human dosage compensation implies the operation of natural selection to enhance female fitness through tuning of Xi expression, gene by gene. An important question for the future is whether and to what extent the tuning of Xi expression is conserved between humans and other mammals.

The insights into Xi and Xa chromatin reported here are grounded in the linear modeling/sex chromosome aneuploidy (LM/SCA) approach that our laboratory developed for transcriptomic studies of Xi and Xa. These LM/SCA analyses of Xi and Xa transcriptomes integrated three factors: 1) the widespread occurrence in human populations of sex chromosome aneuploidy, with otherwise diploid individuals carrying as few as one and as many as five sex chromosomes, 2) the strongly validated n-1 rule, whereby one X chromosome per cell is an Xa and any and all others are in the Xi configuration, and 3) linear modeling of X-linked transcript levels to mathematically deduce the molecular impact of Xi and Xa without physically isolating or genetically tagging them^9,21,22^. These LM/SCA analyses of Xi and Xa transcriptomes demonstrated: that Xi modulates Xa gene expression (both positively and negatively); that Xi-expressed genes are consistently expressed at reduced levels on Xi as compared with Xa; that relative expression from Xi and Xa tends to be conserved, gene by gene, across human cell types; and that thousands of autosomal genes are transcriptionally responsive to Xi and/or Chr Y. The present work demonstrates that the methods and logic of our LM/SCA studies of Xi and Xa transcriptomes can be extended and adapted to the chromatin marks prioritized here. We anticipate that richer and more complete understandings of Xi and Xa will emerge from future adaptations of the LM/SCA platform to additional omics targets and technologies.

### Limitations of this study

We performed this study in lymphoblastoid cell lines (LCLs), which represent a highly proliferative, EBV-immortalized system. Future studies will be required to determine the extent to which our findings generalize across diverse cell types *in vitro* and *in vivo*. Though the chromatin mark differences associated with Xi copy number likely reflect the chromatin of Xi itself, some changes could arise from modulation of Xa chromatin by Xi. Finally, the bulk data presented here necessarily provides an averaged view across any cellular heterogeneity that might exist. Future technological developments may enable single-cell analysis.

## RESOURCE AVAILABILITY

### Lead contact

Further information and requests for resources and reagents should be directed to and will be fulfilled by the lead contact, David C. Page.

### Materials availability

Cell lines used in this study are available upon request to the lead contact.

### Data and code availability

Raw, de-identified RNA-sequencing data from human cell cultures has been deposited to dbGaP under accession number phs002481.v6.p1. Processed data and original code have been deposited at github (https://github.com/neha-bokil/Xi_chromatin/tree/main/consensusPeaks).

## EXPERIMENTAL MODEL AND SUBJECT DETAILS

### Human subjects

Recruitment of euploid and sex chromosome aneuploid individuals has been previously described (references), but is restated briefly here: Blood samples were collected from adults (18 yrs+) recruited through a joint IRB-approved study between the NIH Clinical Center (12-HG-0181) and Whitehead Institute. Extensive karyotyping was performed on primary blood cells derived from sex chromosome aneuploid individuals recruited through the NIH Clinical Center; of 1000 karyotyped cells, the dominant karyotype for the diagnosed aneuploidy was, on average, 94% ± 8.7% of cells. Blood samples from individuals with sex chromosome aneuploidies, and euploid family members, ranging in age from 4-44 years were contributed by the Focus Foundation. Additional LCLs were obtained from the Colorado Children’s Hospital Biobank and Coriell Research Institute.

## METHOD DETAILS

### Cell culture

All lymphoblastoid cell lines (LCLs) were derived in our lab previously^9,21^. We cultured LCLs in 5 mL complete RPMI (RPMI 1640 [Gibco], 25 mM HEPES, 15% FBS [Hyclone], 1.25 ug/mL amphotericin B [Gibco], 3.33 ug/mL gentamycin [Gibco], 100 IU/mL penicillin-streptomycin [Lonza], pH 7.2) in T25 flasks. Once the media turned yellow (acidified), it was removed, and cells were washed with PBS, resuspended in 20 mL media, and moved to T75 flasks for 2-3 d. For collection, cells were counted using the Countess II cell counter (Life Technologies) and trypan blue exclusion. Cultures with >90% cell viability were used in all experiments. To preserve cells for CUT&RUN, cells were washed in PBS, resuspended in freezing media (LCL media + 10% DMSO), distributed in batches of 1 or 1.5 million cells into vials, and viably frozen at -80°C in a Mr. Frosty Freezing Container (Nalgene).

### CUT&RUN, library preparation, and sequencing

We performed CUT&RUN assays as previously described^32^. Briefly, cells were washed with wash buffer twice and incubated with Ca^2+^-activated concanavalin A beads for 10 min. Next, cells were blocked with blocking buffer (wash buffer + EDTA) at 25°C for 5 min. After an additional wash step, samples were incubated with a 1:100 dilution of the appropriate antibody (or IgG) in digitonin buffer (0.05% digitonin in wash buffer) for at least 2 h at 4°C. Samples were then incubated with pA/pG-MNase (Epicypher) at 4°C for 1 h. After two additional washes with digitonin buffer, Ca^2+^ was added to activate pA/pG-MNase and samples were incubated in ice water for 30 min. Next, EGTA-STOP buffer was added, and samples were incubated at 37°C for 20 min. For K27me3 and K4me3 experiments, DNA was extracted via the Nucleospin gel and PCR Cleanup Kit (ThermoFisher); for CTCF experiments, DNA was extracted via phenol/chloroform/chloroform extraction. Library preparation was performed using the KAPA DNA Hyperprep kit. Paired-end sequencing (50 bp x 50 bp or longer) was performed on a HiSeq 2500 or NovaSeq 6000 (Illumina).

### Data processing and analysis

All analyses were performed using human genome build hg38 “analysis set”. In this set, pseudoautosomal regions are masked on the Y chromosome so that these regions only appear once in the genome (on chromosome X). Reads were aligned using bowtie2^33^ with options “--local --very-sensitive-local --no-mixed --no-discordant --phred33 -I 10 -X 700”. For annotation, we used a previously developed custom version of the comprehensive GENCODE v24 transcriptome annotation that includes protein coding genes and well-characterized lncRNAs^34^.

For each target (K4me3, K27me3, CTCF), a subset of nine samples (three from each of the following karyotypes: 46,XY, 46,XX, and 49,XXXXY) was used to call peaks using macs2 callpeak in paired-end mode, specifying the “--broad” option only for K27me3 peaks. Within each karyotype, we identified peaks that occurred in at least two of the three lines using the “merge” function in the bedtools suite^35^. Next, peaks from the three karyotypes were merged, and peaks within 150 bp of each other were combined to form a consensus peak set for each target. Peaks were designated as “promoter peaks” if they were located, at least in part, within 1 kb of an annotated transcription start site. CPM-normalized coverage files were generated with the “bamCoverage” function in the deepTools suite. Coverage tracks and peaks were visualized using trackDJ^36^.

In our consensus peak set, there were 737 total CTCF peaks on the X; however, 190 could not be easily attributed to either Xa or Xi using our previous strategy. We thus relaxed our requirements for assigning these peaks; we instead only required the peak to be present in any one of three 46,XY lines to be attributed to Xa, and a linear regression slope FDR < 0.1 to be assigned to Xi.

For all samples, we used featureCounts^37^ in the Rsubread package in R to quantify reads in all regions of interest: peaks, promoters, gene bodies, and 1-kb windows across Chr X. Counts from technical replicates were added together. To account for the different copy numbers of sex chromosomes, counts were normalized to autosomal library size using DESeq2^38^.

### Linear modeling to identify regions affected by changes in Xi copy number

Across all regions of interest (peaks, promoters, gene bodies, and 1-kb windows tiling Chr X), we used the following equation to perform linear modeling of K4me3, K27me3, CTCF, control mouse IgG, and control rabbit IgG counts using the lm() function in R:

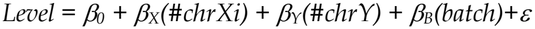

“Level” represents read counts at a region of interest, *β*_*0*_ represents the intercept, the coefficient *β*_*X*_ represents the effect of each copy of Xi, and the coefficient *β*_*Y*_ represents the effect of each copy of Chr Y.

We adjusted the resulting p values for multiple hypothesis testing using the p.adjust() function in R with the Benjamini-Hochberg method. We considered regions or features with a false discovery rate (FDR) < 0.05 to be significant. We assigned peaks with a significant *β*_*X*_ value to Xi.

We conducted negative-control experiments with IgG to confirm that changes in K4me3, K27me3, or CTCF signal were not an artefact of increased background with increasing numbers of X chromosomes (Fig. S1F). Normalizing IgG control libraries to the same depth as experimental libraries results in artefactual inflation of background signal. To account for this, we downscaled IgG counts prior to analyses. Specifically, to compare “background” counts from each target (K4me3, K27me3, or CTCF) to its corresponding negative control (rabbit IgG, mouse IgG, or rabbit IgG with phenol/chloroform extraction, respectively), we examined 1-kb windows that did not overlap the reference peakset for a given target. For these windows, we divided *β*_*0*_ of each target by *β*_*0*_ of its relevant control, and used the first quartile value as a scaling factor (*k*). The scaling factors for K4me3, K27me3, and CTCF were 0.391, 0.108, and 0.418, respectively. This scaling factor was used to adjust *β*_*0*_ and *β*_*X*_ for all regions of interest:

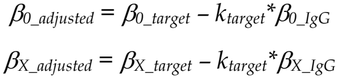

Standard errors for *β*_*0*_ *and β*_*X*_ were adjusted accordingly:

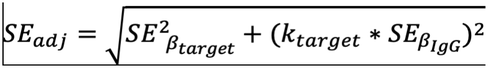

To compute normalized change in K4me3 or CTCF levels per Xi (ΔK4me3_X_ or ΔCTCF_X_), we divided *β*_*X_adjusted*_ by *β*_*0_adjusted*_ for each peak annotated as being in a promoter. Standard error was calculated accordingly:

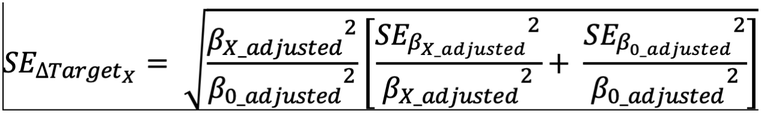

Calculation of ΔK27me3_X_ was not informative because *β*_*0_adjusted*_ ≈ 0 at most expressed genes. Instead, *β*_*0*_ and *β*_*X_adjusted*_ calculated for gene bodies were divided by gene length (in kb) to make them comparable across genes. Their standard errors were then adjusted by dividing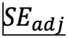 by gene length.

### Assigning peaks to Xa and/or Xi

For K4me3 and K27me3, we designated Xa peaks as those present in at least two of three 46,XY lines examined, and we designated Xi peaks as those associated with a significantly positive slope (FDR < 0.05) in our linear modeling analysis. For CTCF, we designated Xa peaks as those present in any of three 46,XY lines examined, and we designated Xi peaks as those associated with a positive slope (FDR < 0.1) in our linear modeling analysis. When comparing K4me3 and CTCF levels on Xa and Xi at genes with multiple promoter peaks, we considered the peak with the highest intercept. In the case of *XIST*, which is only expressed from Xi, we considered the peak with the highest slope.

## ACKNOWLEDGEMENTS

We thank members of the Page Laboratory, especially Alisa K. White, Jordana C.B. Bloom, Daniel W. Bellott, Jennifer F. Hughes, and Rebecca M. Malcore for critical reading and comments on the manuscript; Gabriel Cho for technical support; and Jorge Adarme and Susan Tocio for laboratory support. We thank the Whitehead Genome Technology Core facility for library preparation and sequencing. This work was supported by grants from the National Science Foundation Graduate Research Fellowship (N.V.B), the Simons Foundation Autism Research Initiative (D.C.P.) and the Howard Hughes Medical Institute (D.C.P.) as well as philanthropic support from The Brit Jepson d’Arbeloff Center on Women’s Health, Arthur W. and Carol Tobin Brill, Matthew Brill, Charles Ellis, The Brett Barakett Foundation, Howard P. Colhoun Family Foundation, Seedlings Foundation, and Knobloch Family Foundation.

## AUTHOR CONTRIBUTIONS

N.V.B and D.C.P. conceptualized the project and wrote the manuscript. N.V.B performed the experiments and computational analyses.

