## Supplemental Figures for "Epigenetic attenuation and tuning of gene expression on the human inactive X chromosome"

### Figure S1

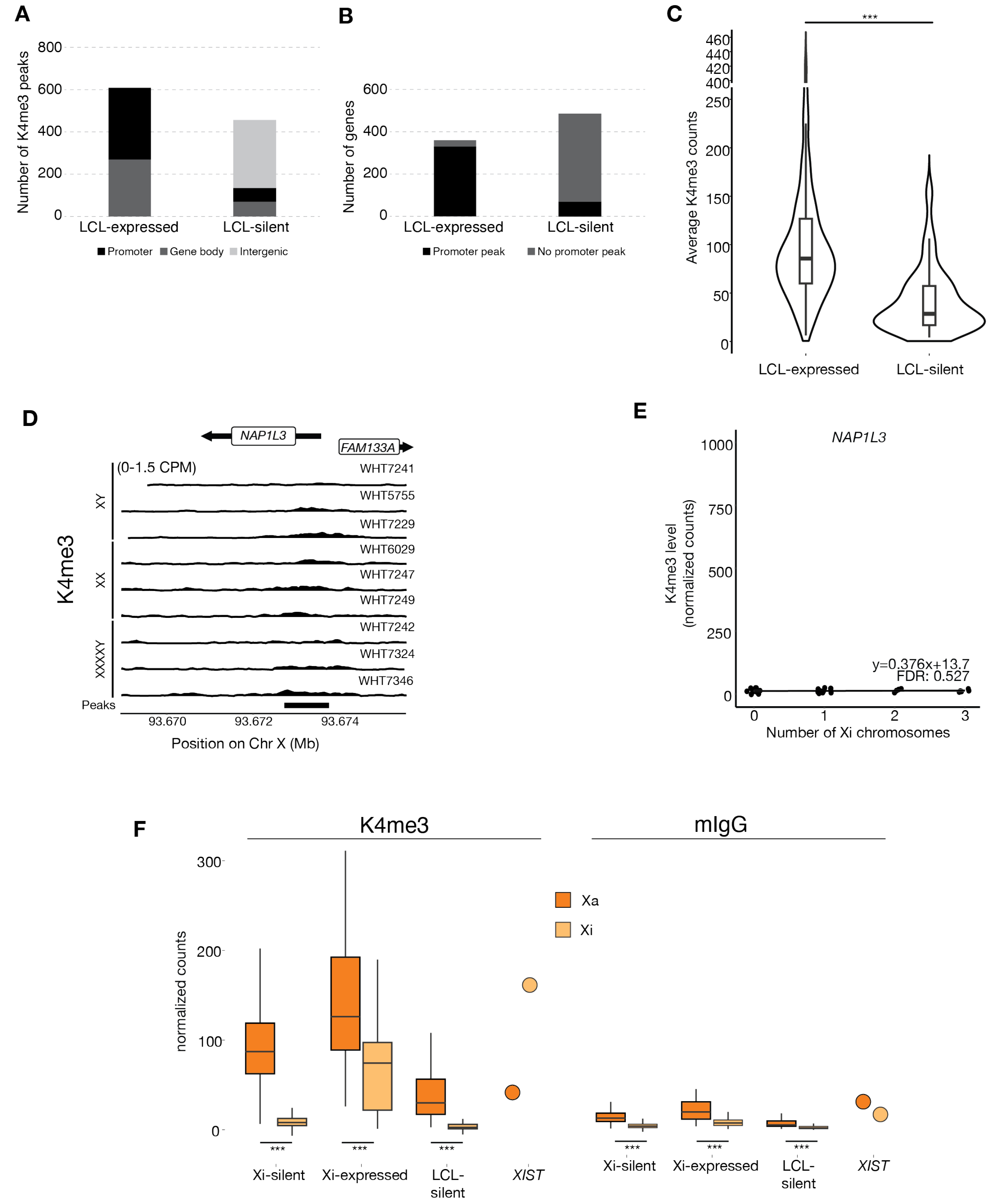


**Figure S1: K4me3 levels and expression status of Chr X genes, related to Figure 2.**
**A**: Locations of all Chr X peaks in the K4me3 consensus peak set. **B**: Numbers of LCL-expressed and LCL-silent Chr X genes with and without promoter K4me3 peaks. **C**: Average K4me3 levels in promoter peaks of LCL-expressed genes is higher than those at LCL-silent genes. **D**: CUT&RUN genome browser tracks from nine cell lines at *NAP1L3*, an LCL-silent gene. Y-axis scale is 0-1.5 counts per million (CPM). **E**: Linear modeling of K4me3 levels at *NAP1L3* promoter peak shows low K4me3 levels on both Xa and Xi. **F**: Differences in K4me3 levels across expression categories cannot be explained by background mIgG counts.

### Figure S2

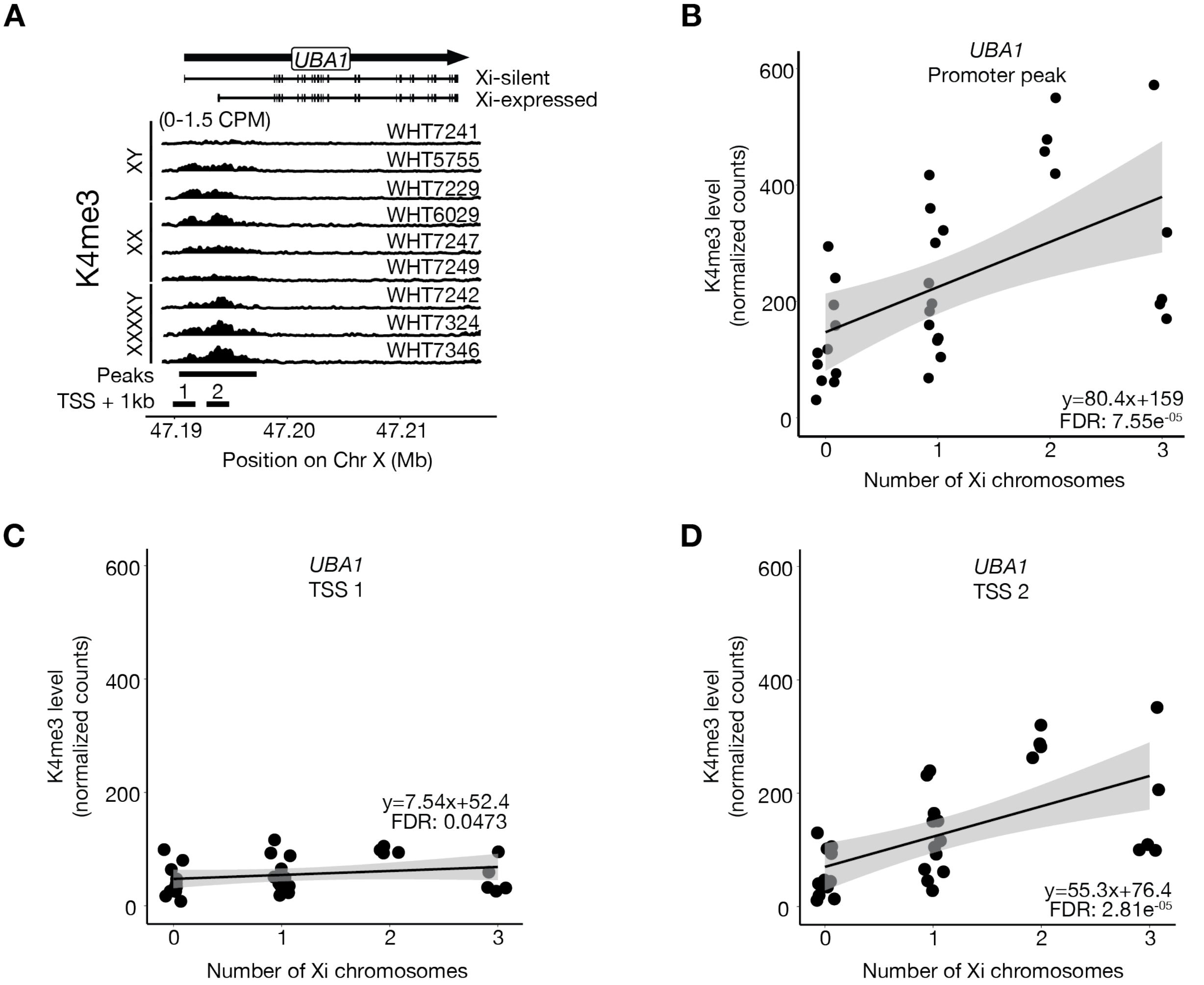



**Figure S2: Xi K4me3 levels differ at the two transcriptional start sites of *UBA1*, related to Figure 2.** **A**: Genomic tracks indicating K4me3 levels at peaks and transcriptional start sites of *UBA1*. Y-axis scale is 0-1.5 counts per million (CPM). **B**: Linear modeling of the peak at the *UBA1* promoter, which spans both TSS's, shows presence of K4me3 on Xi. **C**: Low Xi levels of K4me3 at *UBA1*'s 5’ TSS, which corresponds to its Xi-silent isoform. **D**: High Xi levels of K4me3 at *UBA1*'s 3’ TSS, which corresponds to its Xi-expressed isoform.

### Figure S3

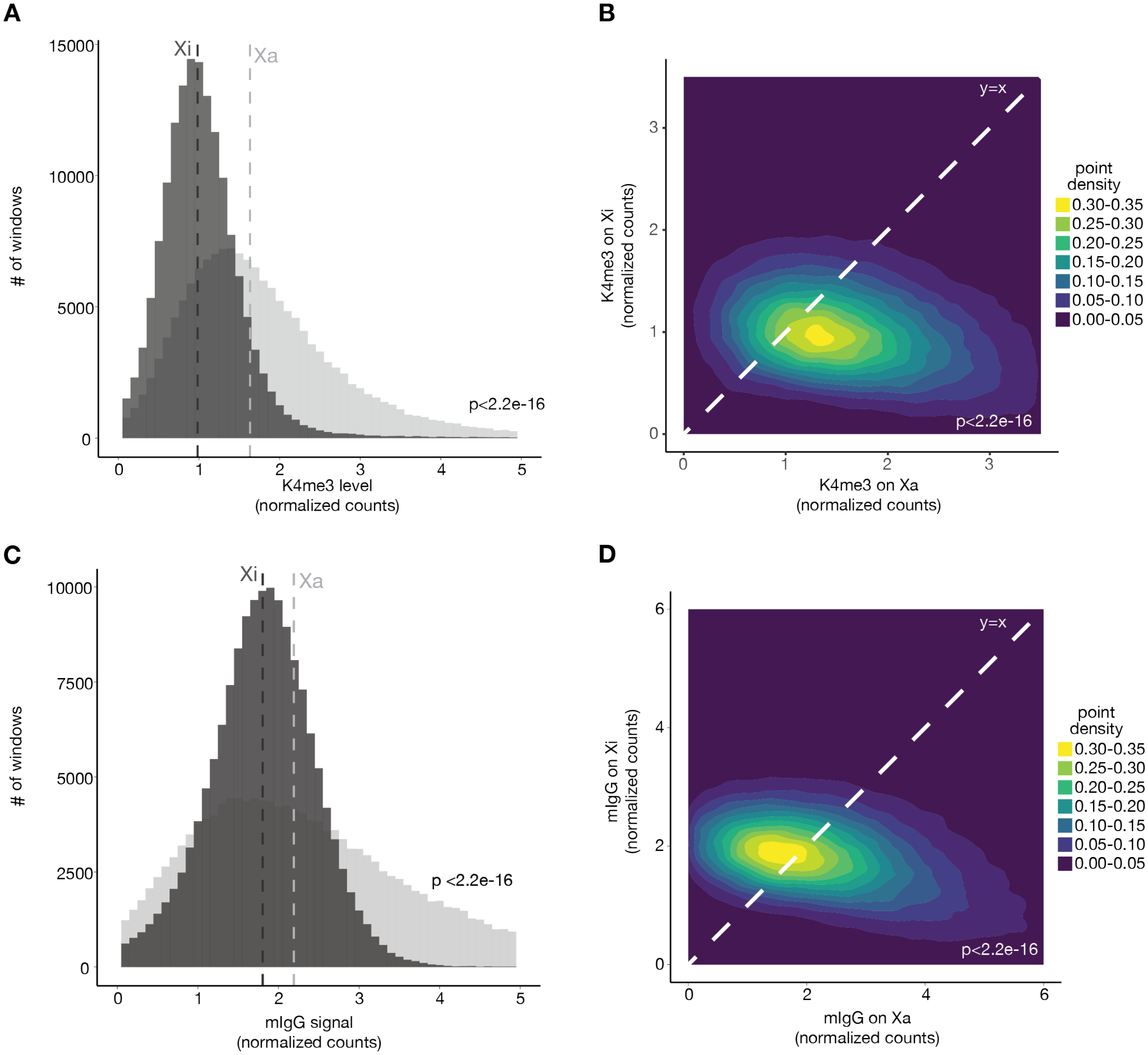


**Figure S3: Chromosome-wide landscape of K4me3 on Xa and Xi, related to Figures 2 and 3. A**: Distribution of Xa and Xi K4me3 levels across 1-kb windows of Chr X. **B**: Density diagram comparing Xa and Xi K4me3 levels in each 1-kb window. **C:** Distribution of background IgG counts across 1-kb windows. **D**: Density diagram comparing Xa vs Xi background IgG counts for each 1-kb window. Mann-Whitney U test was used to compare distributions presented in histograms; Wilcoxon signed-rank test was used to compare Xa vs Xi levels across 1-kb windows.

### Figure S4

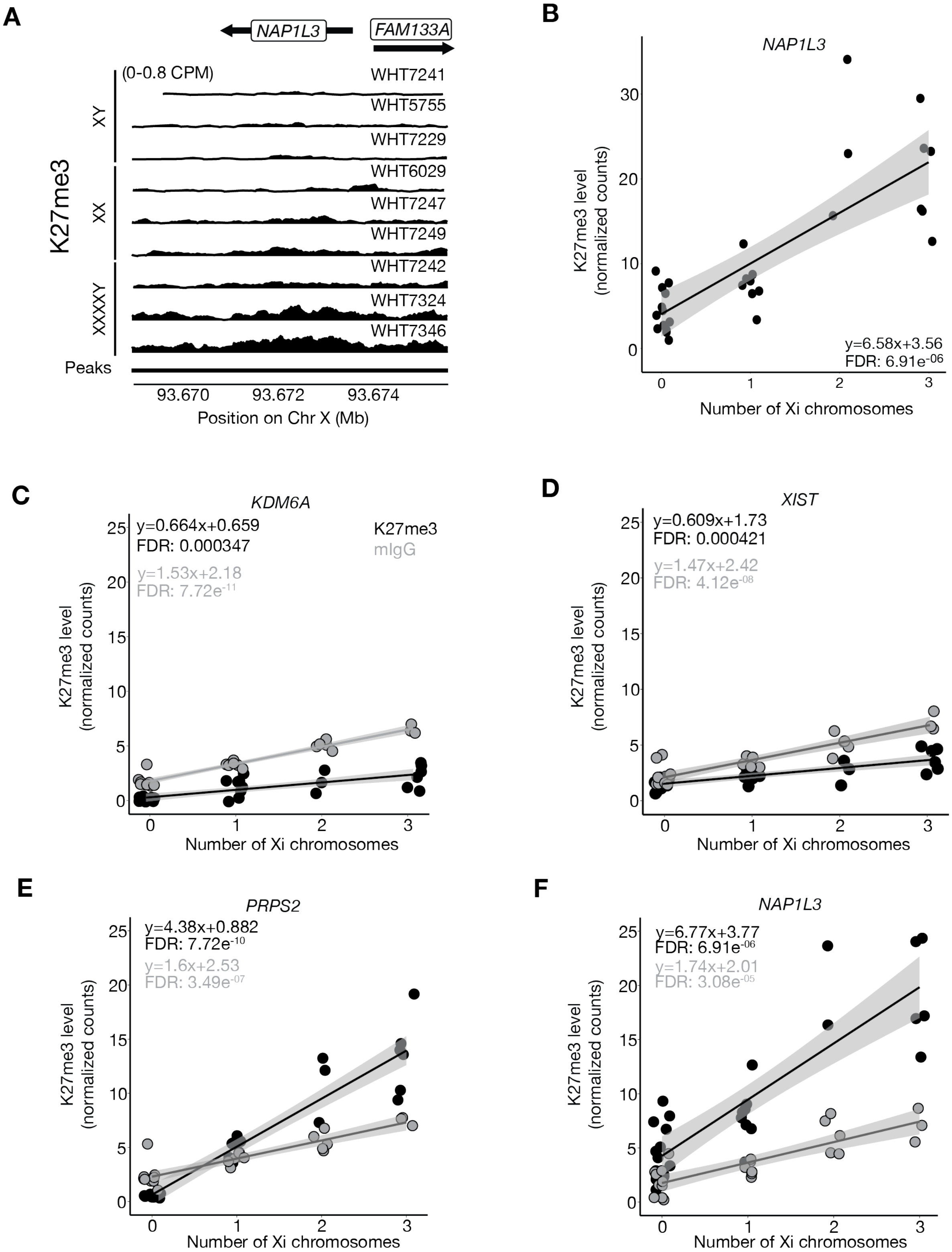



**Figure S4: K27me3 signal does not go above background signal for Xi-expressed genes, related to Figure 3.** **A**: CUT&RUN genome browser tracks from nine cell lines at *NAP1L3*, an LCL-silent gene. Y-axis scale is 0-0.8 counts per million (CPM). **B**: Linear modeling of K27me3 levels at *NAP1L3* promoter peak shows high K27me3 levels on both Xa and Xi. **C-D**: Linear modeling of K27me3 levels (black) and background signal (gray) across *KDM6A* and *XIST*, which are expressed from Xi. **E-F**: Linear modeling of K27me3 levels and background signal across *PRPS2* and *NAP1L3*, which are Xi-silent.

### Figure S5

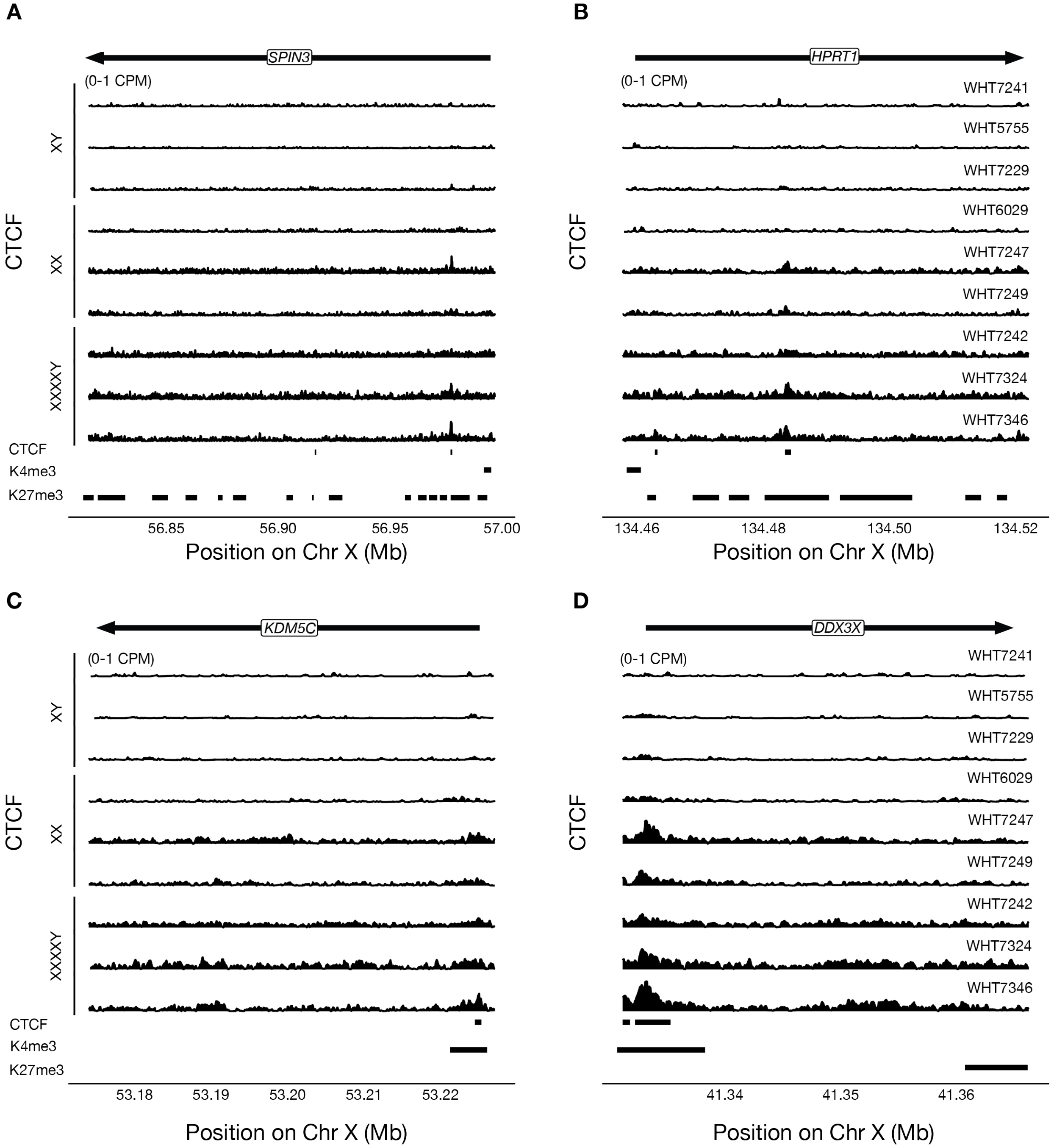


**Figure S5: Promoter CTCF binding occurs at Xi-expressed genes but not Xi-silent genes, related to Figure 4. A-B**: CTCF tracks of Xi-silent genes *SPIN3* and *HPRT1*. **C-D**: CTCF tracks of Xi-expressed genes *KDM5C* and *DDX3X*. Y-axis scale for each panel is 0-1 counts per million (CPM).
